# Non-invasive classification of honey bee crop fullness and nectar concentration using low-cost multispectral sensors

**DOI:** 10.64898/2026.12.22.776290

**Authors:** Babur Erdem, Zachary Y. Huang

## Abstract

Monitoring honey bee foraging behavior requires information about the resources foragers bring back to the colony. However, hive entrance counters provide limited information about liquid carried internally in the honey crop. Crop contents are not visible externally, and direct measurements require extraction or dissection. Direct measurements require extraction or dissection. We report the development of a low-cost multispectral system for non-invasive classification of crop fullness and crop-liquid concentration in intact workers. Paired AS7341 sensors measured abdominal spectra and reference illumination under shaded sunlight. Spectral measurements were validated against dissected crop mass and refractometric concentration. Gradient-boosting classifiers distinguished crop mass >5 mg from ≤5 mg and, among crop-positive bees, liquid concentration ≥15% from <15%. Performance was evaluated using nested five-fold cross-validation at the individual-bee level. At a prespecified decision threshold, precision was 82.8% for crop fullness and 80.4% for concentration, with balanced accuracies of 62.3% and 62.0%, respectively. Areas under the receiver operating characteristic curve (ROC AUC) were 0.698 and 0.635, indicating modest discrimination. The models were integrated into a desktop application for spectral acquisition and prospective classification. This approach demonstrates the feasibility of using inexpensive multispectral sensors to assess crop state without extracting its contents and provides a foundation for behavioral studies and future hive-entrance monitoring of nectar carriage.

## 1. Introduction

Honey bees (*Apis mellifera* L., Apidae, Hymenoptera) have substantial agricultural and ecological importance through their contribution to the pollination of cultivated and wild flowering plants. Managed colonies provide pollination services for a wide range of crops, supporting agricultural production alongside wild pollinators [1]. Honey bees are also widespread floral visitors in natural habitats, where their contribution to plant–pollinator interactions varies among species and environments [2]. These interactions arise through foraging, making this behavior central to understanding both how honey bees acquire resources and how they contribute to pollination.

Foraging encompasses the search for, collection, and transport of resources from the environment to the colony. Specialized honey bee workers (foragers) collect nectar and pollen as their principal food resources, while also gathering water and plant resins for other colony functions. Nectar supplies carbohydrates, whereas pollen provides proteins and lipids needed for colony maintenance and development [3,4]. Resource collection is regulated through both individual behavior and colony-level allocation of foragers, allowing colonies to adjust their collection effort in response to nutritional needs [3]. Automated monitoring has discovered substantial variation in foraging activity among individual workers, whose contributions can also change with social conditions [5]. Because individual foragers differ in their activity and collection performance, measurements at the individual level help characterize variation that colony-level activity counts cannot resolve [5,4]. Understanding foraging behaviors therefore requires information about both the trips bees undertake and the resources they bring back.

Nectar is a major carbohydrate source for honey bees, carried in the honey crop (part of the foregut, hereafter referred to as “crop”) of foragers, supporting the energetic demands of flight and colony activities and providing the raw material for honey reserves. Its sugar concentration is also inversely related to the amount of water that must be removed during processing into honey [6]. Information on both the amount and sugar concentration of liquid carried in the crop is therefore important for assessing the nutritional return of individual foraging trips. Returning-forager mass can be negatively associated with crop-liquid sugar concentration, indicating that resource quantity and concentration provide different information about a collected load [7]. Crop contents are also relevant to behavioral experiments because crop filling and recent feeding experience can influence sucrose responsiveness. In particular, crop fullness can alter the threshold for eliciting the proboscis extension response (PER), independently of sucrose concentration [8]. This relationship is relevant to appetitive conditioning, in which sucrose serves as a reward and feeding state must be controlled to maintain appropriate motivation [9]. Assessing crop load and concentration could therefore complement foraging observations and provide additional information about the feeding state of bees selected for behavioral assays.

Assessing nectar intake also has practical relevance for beekeeping, because information on resource influx and food accumulation can support colony management. Continuous hive weighing provides useful indicators of nectar flow, but weight changes integrate resource collection, consumption, moisture loss, and changes in the number of bees present [10]. Consequently, hive weight alone does not directly characterize the concentration of incoming liquid resources. Measurements of individual crop contents could provide complementary information for interpreting colony-level resource influx, particularly when combined with entrance-activity and hive-weight monitoring.

Several approaches have been developed to monitor honey bee foraging at hive entrances, ranging from mechanical and electromechanical counters to optical sensors and video-based systems [11]. Electronic counters equipped with infrared sensors record incoming and outgoing traffic [12], while systems combining radio-frequency identification, cameras, and balances can associate individual trips with changes in body mass [4]. Computer-vision systems can recognize pollen-bearing workers using deep learning [13]. Video analysis can also combine bee detection and tracking with identification of marked individuals and recognition of pollen payloads [14]. However, these measurements provide limited information about liquid transported internally in the crop. The absence of visible pollen does not establish nectar carriage, because non-pollen trips may include water collection or unsuccessful foraging [4]. Likewise, body-mass changes alone cannot establish the sugar concentration of a collected load. Assessing crop contents therefore requires complementary measurements of the internally carried liquid.

Direct assessment of crop contents commonly involves extracting liquid and measuring its amount and concentration. Crop liquid can be collected through induced regurgitation into capillary tubes, with volume determined from the liquid column and concentration estimated by refractometry [15]. Alternatively, the crop can be removed by dissection to obtain its contents for analysis [6]. These procedures provide direct biological measurements but require removal of the liquid or the crop itself. Dissection kills the subject and prevents subsequent observation of the same bee, while induced regurgitation changes its crop load; abdominal compression may also cause injury and has been discouraged in protocols intended to preserve bees for conditioning experiments [9]. An approach that assesses crop contents without extracting liquid would therefore be useful when the bee’s existing load needs to be preserved for further observation or experimentation.

Multispectral sensing offers a potential approach to assessing biological materials without extracting their contents. Near-infrared spectroscopy of aqueous sucrose, glucose, and fructose solutions has demonstrated concentration-dependent spectral changes, alongside effects of temperature and interactions with water [16]. These findings provide a physical rationale for investigating concentration-related spectral information, although they do not establish selective sugar detection with a limited set of broad spectral channels. In agricultural applications, a simplified LED-based visible/NIR instrument has been used to estimate grape ripening parameters, including soluble-solids content [17]. A portable system using an AS7265x sensor chipset has been evaluated for predicting apple soluble-solids content [18]. Another study evaluated a low-cost wearable system using AS7263 sensors for soluble-solids assessment in apples, grapes, peaches, and cherries, with performance varying among fruit species [19]. The AS7341 sensor has been incorporated into a system for classifying chilling injury in mangoes, demonstrating its application to the assessment of biological tissue condition [20]. In honey bees, visible and near-infrared spectroscopy of queen abdomens has been used to distinguish mated from virgin queens, providing a precedent for classifying bee physiological status from abdominal spectra [21]. Together, these studies motivate investigating whether low-cost multispectral sensors can provide information about the crop contents of intact worker bees. However, extending this approach to intact bees requires validation against direct biological measurements, because the recorded signal may reflect surrounding tissues, scattering, and measurement geometry as well as the crop and its contents.

This study provides the first evaluation of low-cost multispectral sensing for non-invasive classification of both crop fullness and crop-liquid sugar-concentration categories in intact honey bee workers. Using paired, commercially available AS7341 sensors, we recorded abdominal spectra alongside an illumination reference and developed predictive models validated against crop mass and refractometric measurements. The approach produces two sequential binary outputs: a classification of crop fullness, followed by a classification of crop-liquid concentration among bees classified as carrying a crop load. The resulting models were integrated into a desktop application for prospective measurements. Our aim was to establish the feasibility of an accessible optical approach for assessing crop state without extracting its contents, with potential applications in foraging research and behavioral experiments.

## 2. Materials and Methods

The methodology comprised three connected components: a spectral measurement system used during both dataset construction and operation, acquisition of biological reference data and development of the predictive models, and deployment of the fitted models in a graphical user interface. An individual bee was the biological and validation unit. Repeated spectral readings were technical replicates and were aggregated before model fitting or performance evaluation.

### 2.1. Spectral measurement system

The custom instrument used two ams OSRAM AS7341 multispectral breakout boards, two Arduino Uno boards, one breadboard, and a paired three-dimensional printed optical fixture (Figure 1). One optical channel measured light transmitted through and scattered by the intact abdomen, whereas the second measured incident illumination through a corresponding blank optical path. Ambient shaded sunlight provided the illumination. A dedicated Arduino and USB serial connection for each sensor created independent I2C buses and avoided the address conflict produced by two identical AS7341 devices on a single bus.

**Figure 1.**
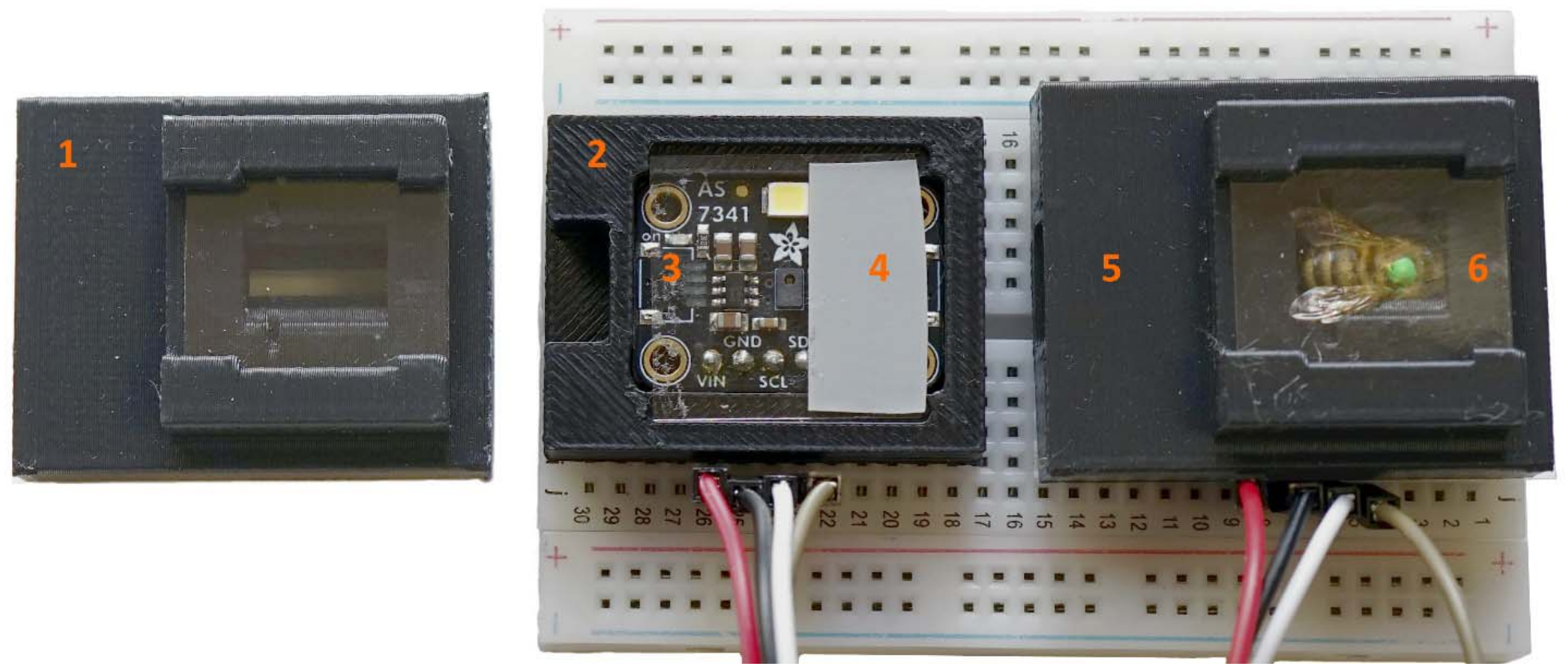
Components and assembly of the spectral measurement unit. (1) Bee casing (removed from the sensor base in item 2); (2) sensor base; (3) AS7341 sensor board; (4) partially covered glass slide 1; (5) bee casing mounted on the sensor base; and (6) a glass slide 2 covering a bee inside the bee casing. Two identical assemblies were used for the bee and blank-reference measurements.

The fixture comprised two copies each of the bottom part for the sensor base and the upper part for the bee casing. The sensor base (Figure 1, item 2) measured 28.0 x 36.0 x 7.8 mm and incorporated a through-slot through which the sensor header pins entered the breadboard, a stepped board seat, and edge cutouts. The bee casing measured 32.2 x 40.2 x 16.7 mm and incorporated cover-slide guides and a curved central recess for repeatable abdominal positioning. A microscopy cover slide (Figure 1, item 4) was placed above each upward-facing sensor and partially masked so that a defined transparent region remained over the detector. A second slide (Figure 1, item 6) was inserted through the casing guides. The bee channel aligned the abdomen over the clear optical region; the reference channel used the same sensor, glass, mask, and casing arrangement without a bee (Supplementary File 1, Assembly manual).

Each AS7341 board was connected to its own Arduino through VIN, GND, SDA, and SCL. On the Arduino Uno, SDA and SCL corresponded to A4/SDA and A5/SCL. The regulated breakout boards were powered from 3.3 V, and both boards communicated with the acquisition computer through USB at 115,200 baud rate. The same Arduino firmware was installed on both boards. The firmware used the Wire and Adafruit_AS7341 libraries, accepted PING or INFO, SET <GAIN> <INTEGRATION_MS>, and READ commands, and returned newline-delimited JSON records. Successful READ records contained F1-F8, Clear, NIR, gain, ATIME, ASTEP, and calculated integration time; detection, command, or acquisition failures returned explicit error records.

The recorded channels were F1-F8, Clear, and near-infrared (NIR). The nominal center wavelengths of F1 to F8 were approximately 415, 445, 480, 515, 555, 590, 630, and 680 nm, respectively; Clear and NIR were retained as broadband channels [22]. The bee sensor operated at 512x gain. The reference sensor used 32x or 16x gain to avoid saturation. Both sensors used ATIME = 1 and ASTEP = 53,956, corresponding to a calculated integration time of 300.00092 ms. The desktop software sent gain and integration-time settings independently to both sensors and displayed the returned settings for operator inspection.

Each cold-immobilized bee was positioned with the abdomen aligned over the bee-sensor opening. The acquisition program opened two different serial ports and released synchronized worker threads that issued paired READ commands. For dataset collection, paired bee–reference measurements were acquired individually by manual triggering, with three technical readings per bee. The available readings were averaged for each channel before model development. The prospective desktop application subsequently implemented automatic acquisition of three paired readings separated by a 250 ms software delay. The desktop implementation required different serial ports, responses from both sensors after settings commands, and the presence of all ten channels in each returned pair. Counts at or above 65,535 were flagged as digital saturation. Available raw records were retained for audit, but a saturated or incomplete desktop batch produced no prediction. For model development, a bee was excluded if any of its recorded technical replicates were saturated.

AS7341 digital counts depended on sensor gain and integration time. For sensor *s* and spectral channel *c*, the integration time was calculated as follows:

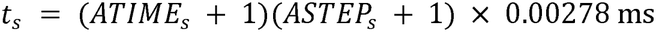

The gain- and integration-time-normalized count rate was then calculated as:

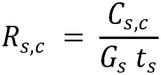

For each spectral channel, paired relative transmission was calculated as:

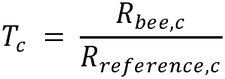

Here, C is the raw digital count; G is the electronic gain multiplier; t is the integration time in milliseconds; R is the gain- and integration-time-normalized count rate; T is the paired relative-transmission value. The index s identifies the bee or reference sensor, and c identifies one of the ten recorded spectral channels. No dark spectrum or additional background subtraction was applied. The blank-reference sensor provided the illumination control. No date- or session-based correction was applied, and these variables were not used for prediction, calibration, threshold selection, or cross-validation. Because the optical signal also included scattering, alignment effects, and sensor-to-sensor responsivity differences, T was interpreted as an operational relative-transmission measure rather than absolute physical transmittance.

### 2.2. Data acquisition and model development

#### 2.2.1. Biological sampling and reference measurements

Returning honey bee foragers were obtained from five colonies. Bees were collected at hive entrances and from multiple artificial feeders offering sugar solutions of various concentrations. The feeder network was used to broaden the biological distributions of intact crop mass and crop-liquid concentration rather than to establish experimental treatment groups. Each bee received a unique ID and was handled individually throughout spectral measurement and dissection.

Immediately after collection, bees were placed in a refrigerator until cold-immobilized. Spectral measurements were completed while each bee remained immobile and before coordinated movement recovered. Immediately after spectral acquisition, and while still immobilized, each bee was euthanized by rapid mechanical disruption of the brain, and dissection began without delay. No bee was allowed to recover between spectral measurement and the terminal procedure. This sequence minimized handling time and potential distress while preserving the direct correspondence between the non-invasive measurement and the destructive reference measurements.

Following the terminal procedure, the crop was dissected intact while avoiding rupture or liquid loss. The intact crop was weighed using a precision balance with a readability of 0.0001 g, equivalent to 0.1 mg. Values were recorded in grams and converted to milligrams for analysis.

After weighing, crop liquid was aspirated using an insulin syringe and transferred as a drop to a handheld refractometer. Concentration was expressed as percentage by mass (% w/w), numerically equivalent to the original °Brix readings. Before use, the refractometer was zero-calibrated with purified water, and a laboratory-prepared 30% glucose solution was used as a functional response check. When insufficient crop liquid was available, concentration was recorded as missing and was not imputed. Measured concentration, rather than nominal feeder concentration, was used as the biological reference because crop-liquid concentration may change during collection and return flight [15].

#### 2.2.2. Dataset construction endpoints and spectral preprocessing

Data from a bee were eligible for the crop-fullness analysis when the bee had paired bee and reference measurements, internally consistent biological records across technical rows, finite and positive bee-level mean relative-transmission values in all ten channels, and no digital saturation in either sensor in any recorded replicate. The conditional-concentration analysis additionally required true crop positivity and an available refractometer value.

Two binary endpoints were prespecified. Intact crop mass >5 mg was classified as crop-positive and ≤5 mg as crop-negative. A similar 5 mg honey-sac criterion was used to identify successful foragers [23]. This endpoint distinguished minimal from substantive intact crop mass, rather than anatomical fullness. Among crop-positive bees with a refractometer measurement, values ≥15% were classified as higher concentration and <15% as lower concentration. A similar division at 15% sucrose-equivalent concentration has been used to distinguish water and nectar foragers [24].

The conditional structure was adopted because concentration has a direct interpretation only when sufficient crop liquid is present. For unbiased stage-specific evaluation, the conditional-concentration classifier was trained and tested using the true crop-mass definition rather than the first-stage predicted label.

Relative transmission was calculated separately for every paired technical replicate. The available replicate values were then averaged channel by channel for each bee, producing a ten-element vector ordered F1-F8, Clear, and NIR. Technical replicates were never treated as independent animals. Standard normal variate transformation was applied independently to each bee-level spectrum:

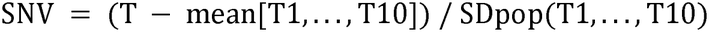

The mean and population standard deviation were calculated across the ten channels of the same bee. This transformation reduced spectrum-wide additive and multiplicative intensity variation and emphasized relative spectral shape. Standard normal variate preprocessing follows the spectrum-wise approach described by Barnes et al. [25].

#### 2.2.3. Model development, validation and statistical analysis

Both endpoints were modeled with scikit-learn’s HistGradientBoostingClassifier [26]. Histogram-based gradient boosting was selected because the relationship between abdominal transmission and crop properties could be nonlinear and could involve interactions among correlated spectral channels. Balanced class weights were used because positive cases were more frequent for both endpoints. The classifier specifications were fixed before the final nested evaluation; the nested procedure estimated generalization performance, calibrated scores, and selected secondary operating thresholds rather than optimizing the model on the pooled test predictions. Fixed classifier specifications are provided in Supplemental Table S1.

Generalization performance was estimated using nested five-fold stratified cross-validation at the individual-bee level. Outer folds were stratified with composite labels that distributed crop-negative, crop-positive/<15%, crop-positive/≥15%, and crop-positive/concentration-missing bees across folds. Each bee occurred in exactly one outer test fold. Outer test bees were excluded from model fitting, calibration, and threshold selection until their final held-out predictions were generated.

Within each outer training set, five-fold inner stratified cross-validation generated out-of-fold training scores separately for the crop-fullness and conditional-concentration endpoints. These inner scores were used to fit the probability calibrator and determine secondary thresholds. Each endpoint-specific classifier was then refitted on the complete outer training set and applied once to the corresponding outer test set. Predictions from the five outer folds were pooled only after every bee had received one held-out prediction. Platt calibration was fitted within each outer training set using inner out-of-fold scores. Scores were clipped to [10 , 1–10 ], converted to logits, and entered into an effectively unregularized logistic-regression model. The fitted mapping was applied only to raw scores from the corresponding outer test fold. The prespecified primary classification rule used the raw class-weighted model score at a threshold of 0.50. Secondary fold-specific thresholds included a Youden threshold maximizing sensitivity plus specificity minus one and a conservative rule-in threshold targeting at least 90% specificity while retaining the highest available sensitivity. A calibrated probability threshold of 0.50 was evaluated diagnostically but was not the primary decision rule.

Discrimination was summarized using ROC AUC and average precision, with positive-class prevalence as the no-skill average-precision reference. Probability accuracy was evaluated using the Brier score, calibration intercept, and calibration slope; p(1 - p), where p was endpoint prevalence, served as the null Brier reference. Operating-point performance was summarized using accuracy, balanced accuracy, sensitivity, specificity, positive and negative predictive values, F1 score, Matthews correlation coefficient, and confusion matrices. Majority-class accuracy was retained as a baseline because accuracy and predictive values depend on prevalence. Ninety-five percent confidence intervals were obtained from 2,000 bootstrap samples drawn with replacement at the bee level from pooled outer-fold predictions. Samples containing only one outcome class were discarded and redrawn.

Feature contribution was assessed by held-out permutation importance. Within each outer test fold, one SNV-transformed feature column was permuted 20 times while the others remained unchanged, and importance was calculated as the reduction in held-out ROC AUC. Fold means were averaged across the five folds, with standard error calculated across fold means. Because spectral channels were correlated, importance was interpreted as model reliance rather than an independent or causal wavelength-specific biological effect.

The analysis was executed in Python 3.12.7 using pandas 2.3.3, NumPy 2.2.6, and scikit-learn 1.9.0. Matplotlib and seaborn generated figures, and openpyxl generated Excel outputs. A base random seed of 2026, with deterministic fold- and endpoint-specific offsets, was used for fold construction, bootstrap sampling, and permutation procedures. The pipeline exported the quality-control audit, settings, outer-fold predictions, fold-level summaries, discrimination and calibration results, threshold-specific metrics, permutation-importance records, curve coordinates, confusion matrices, and article figures.

### 2.3. End-product implementation

After the validation workflow and model specifications had been finalized, the crop-fullness and conditional-concentration classifiers were refitted using all eligible observations and exported as a joblib file with accompanying metadata. The deployment artifact retained the ten-channel predictor order, model specifications, endpoint definitions, fitted calibrators, and primary raw-score decision thresholds of 0.50 for both classifiers. Deployment calibrators and secondary thresholds were estimated from out-of-fold scores generated within the full eligible development dataset. The desktop application used the same count-rate normalization and SNV equations. The all-bee deployment fit was used only for prospective inference; it was not used to estimate article performance. All reported performance estimates were derived from held-out outer-fold predictions.

The final desktop application was implemented in Python using PySide6 for the graphical interface and acquisition workers, pyserial for two-port communication, NumPy for numerical processing, Matplotlib for live spectral plots, and openpyxl for workbook output. The application loaded the serialized models. During routine operation, the user selected the bee and reference serial ports, connected both sensors, inspected the returned exposure settings, entered a bee ID, and initiated a three-replicate measurement batch. The interface acquired the paired readings, calculated normalized count rates and relative transmission, averaged the three spectra using NumPy, applied SNV, and passed the resulting vector first to the crop-fullness classifier. The conditional-concentration classifier was applied only when crop fullness was classified as positive (Figure 2).

**Figure 2.**
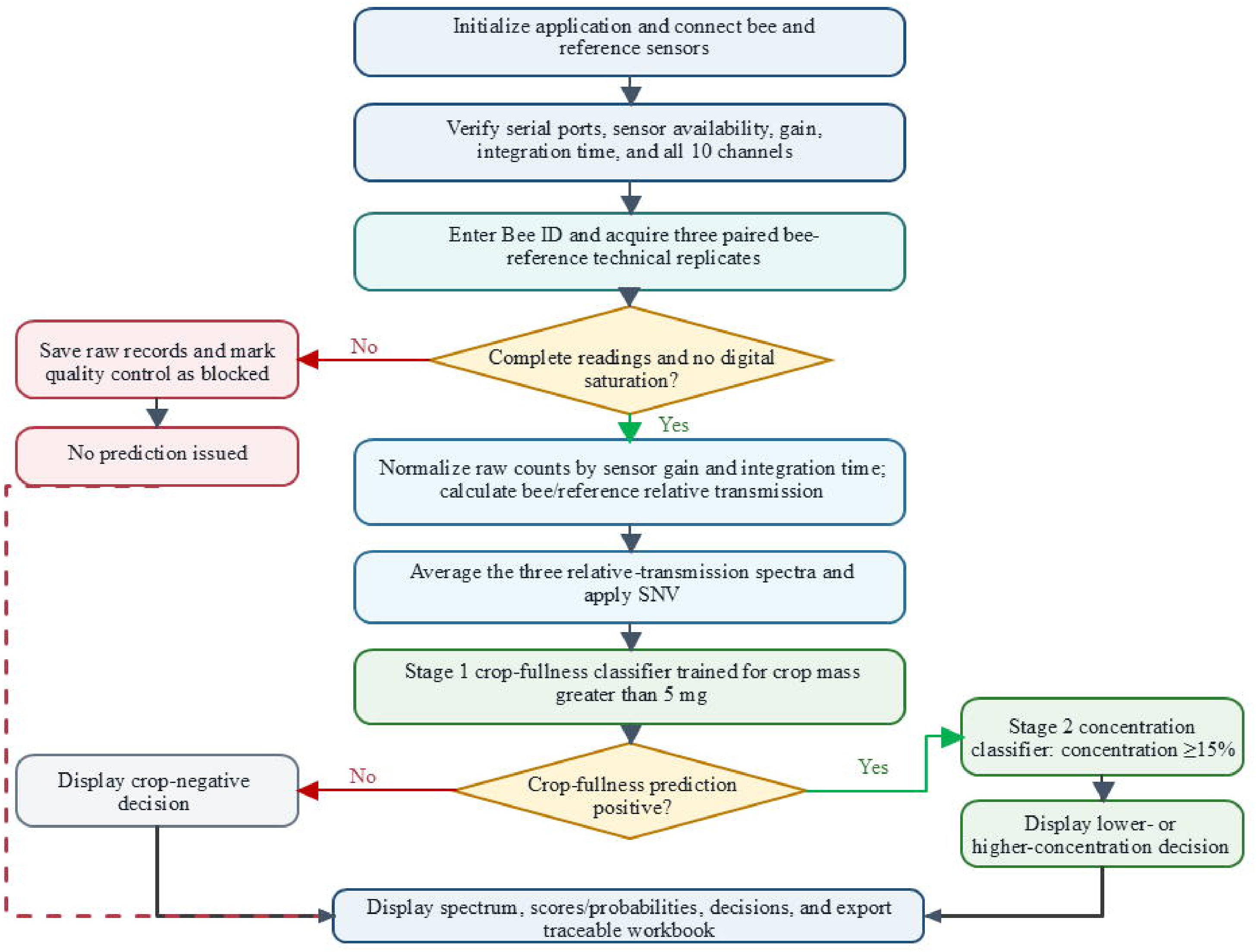
End-product acquisition and hierarchical classification workflow. Settings were applied and displayed for operator inspection; the application checked channel completeness, acquired three paired bee–reference spectra, blocked predictions after incomplete or saturated readings, normalized and averaged valid measurements, applied standard normal variate transformation, and ran the crop-fullness classifier before conditionally applying the concentration classifier.

The interface displayed the relative-transmission spectrum as the primary live output and retained raw bee and reference spectra in a diagnostic view. Crop-fullness and conditional-concentration decisions were presented in separate decision cards together with model scores or probabilities (Figure 3). If saturation occurred, the raw records were saved, quality control was marked as blocked, and no prediction was issued. The output workbook contained a paired measurements worksheet with replicate-level raw and normalized signals and a decisions worksheet with the averaged spectrum, quality-control status, raw scores, calibrated probabilities, binary decisions, and model filename. Date and time remained in the workbook for traceability but were not model inputs.

**Figure 3.**
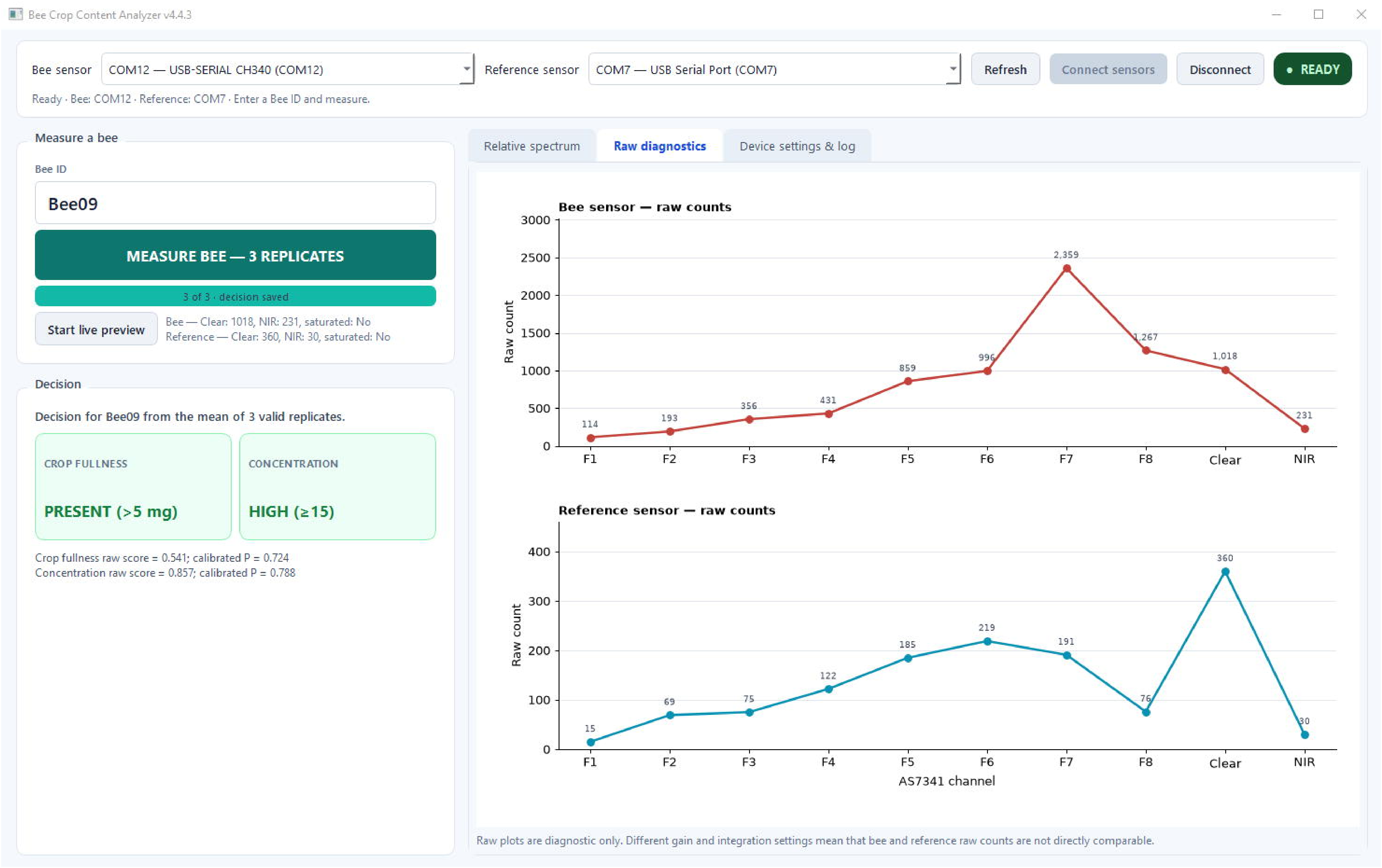
Graphical user interface for prospective spectral measurement and classification. The interface provided separate bee and reference serial-port controls, acquisition of three paired replicates, raw and relative spectral displays, quality-control status, and crop-fullness and conditional-concentration decisions with raw scores and calibrated probabilities.

### 2.4. Ethical statement

The study involved adult honey bees, an invertebrate species, and formal vertebrate-animal ethics committee approval was not required under the institutional framework applicable to the work. For comparative regulatory context, the U.S. Public Health Service Policy applies to live vertebrate animals, and the U.S. Animal Welfare Act regulations define covered animals without including insects [27,28]. Also, according to Article 4(1)(d) of the Regulation on the Working Procedures and Principles of Animal Experimentation Ethics Committees, published in the Official Gazette of the Republic of Türkiye (February 15, 2014, Issue: 28914), an experimental animal is defined as “any non-human vertebrate organism, including free-living or reproducing larval forms, live cephalopods, and mammals from the last third of their normal fetal development, used in procedures” [29].

## 3. Results

### 3.1. Analysis population and endpoint composition

A total of 650 bees with spectral values and crop weights were used for the crop-fullness analysis. Intact crop mass exceeded 5 mg in 497 bees (76.5%; median, 21.8 mg; IQR, 14.7–31.0 mg; range, 5.1–71.7 mg) and was 5 mg or less in 153 bees (23.5%; median, 0.0 mg; IQR, 0.0–2.8 mg; range, 0.0–5.0 mg). Among the crop-positive bees, 486 had a usable refractometer measurement and were included in the conditional-concentration analysis. Of these, 354 had values ≥15% (72.8%; median, 34.3%; IQR, 22.0–40.0%; range, 15.0–65.0%), whereas 132 had values <15% (27.2%; median, 8.0%; IQR, 6.5–10.6%; range, 4.0–14.5%). Eleven crop-positive bees without a usable refractometer measurement were excluded only from the conditional-concentration endpoint. Reference endpoint distributions are shown in Supplemental Figure S1.

### 3.2. Held-out spectral discrimination

The crop-fullness model showed modest discrimination, with a pooled outer-cross-validation ROC AUC of 0.698 (0.648-0.742). The conditional concentration model showed weaker but above-chance discrimination, with a ROC AUC of 0.635 (0.582-0.689). The confidence intervals for both endpoints remained above 0.50. Discrimination and probability-accuracy estimates are summarized in Table 1, and the corresponding receiver operating characteristic curves are shown in Figure 4A. Fold-specific estimates and training-derived thresholds are provided in Supplemental Table S2.

**Figure 4.**
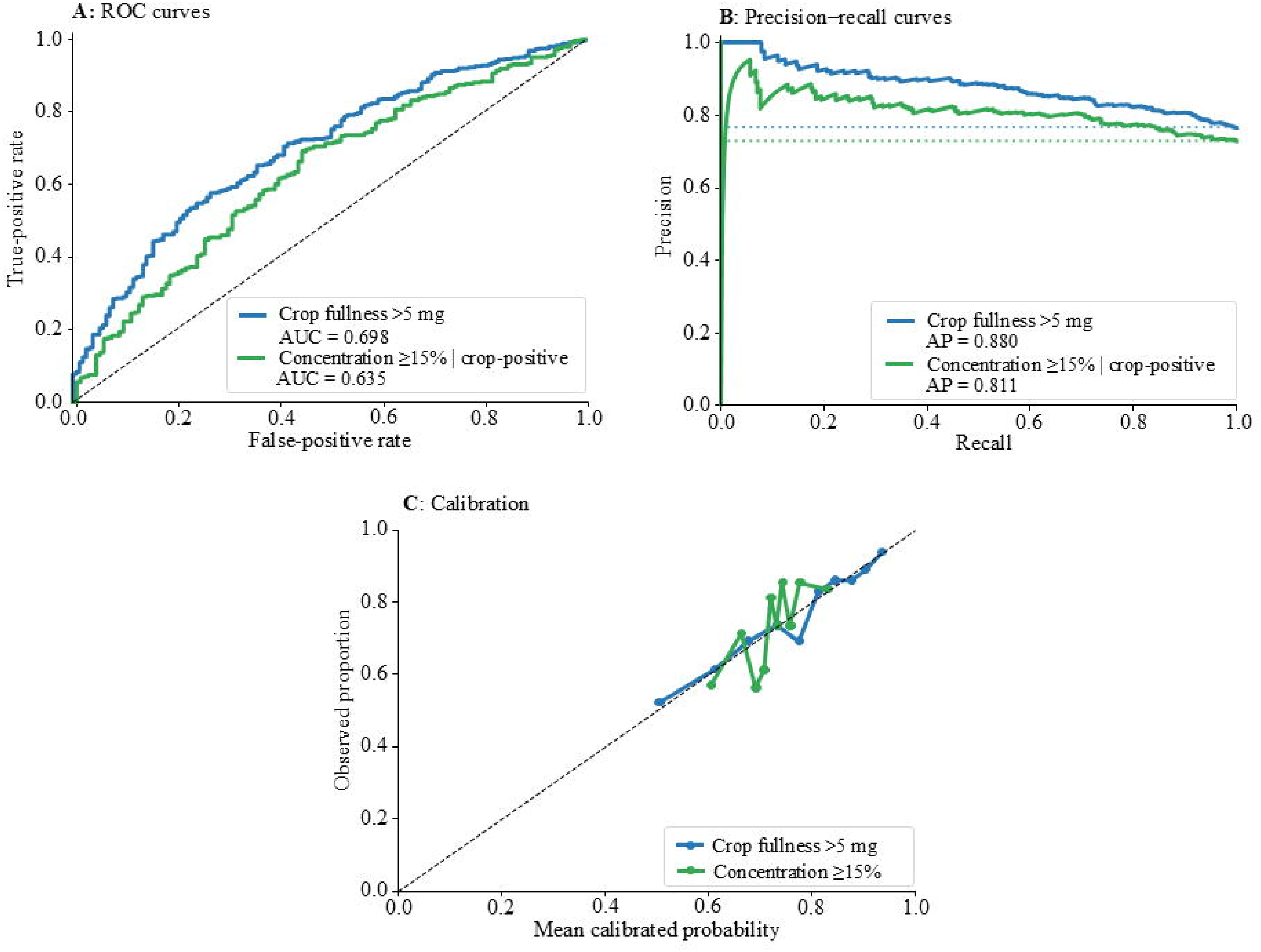
Held-out discrimination and calibration of the two classifiers. (A) Pooled outer-cross-validation receiver operating characteristic and (B) precision–recall curves for crop fullness (crop mass >5 mg) and conditional concentration ≥15% among crop-positive bees; dashed or dotted lines indicate chance or prevalence-based no-skill performance. (C) Reliability plots for nested Platt-calibrated out-of-fold probabilities; points show observed event frequencies within quantile bins of calibrated probability and the dashed diagonal denotes ideal calibration.

**Table 1.** Pooled outer-cross-validation discrimination and probability accuracy. Values are estimates with 95% bootstrap confidence intervals unless no interval is shown. Lower Brier scores indicate better probability accuracy.

| **Metric** | **Crop fullness<br>Crop mass >5 mg** | **Concentration ≥15%<br>among crop-positive bees** |
|---|---|---|
| Raw ROC AUC | 0.698 (0.648-0.742) | 0.635 (0.582-0.689) |
| Calibrated ROC AUC | 0.695 (0.645-0.739) | 0.623 (0.569-0.679) |
| Raw average precision | 0.880 (0.848-0.907) | 0.811 (0.765-0.858) |
| Calibrated average precision | 0.878 (0.846-0.905) | 0.802 (0.755-0.850) |
| No-skill average precision | 0.765 | 0.728 |
| Raw Brier score | 0.192 (0.177-0.209) | 0.229 (0.208-0.250) |
| Calibrated Brier score | 0.165 (0.149-0.184) | 0.192 (0.175-0.210) |
| Prevalence-only Brier score | 0.180 | 0.198 |

Average precision was 0.880 (0.848-0.907) for crop fullness and 0.811 (0.765-0.858) for conditional concentration, compared with prevalence-based no-skill values of 0.765 and 0.728, respectively. Thus, the improvement over the no-skill precision-recall baseline was larger for crop fullness than for conditional concentration. The corresponding precision–recall curves are shown in Figure 4B.

### 3.3 Probability calibration

Nested Platt calibration improved probability accuracy for both endpoints. The crop-fullness Brier score decreased from 0.192 to 0.165, placing the calibrated model below the prevalence-only Brier score of 0.180. For conditional concentration, the Brier score decreased from 0.229 to 0.192 and was slightly below the prevalence-only value of 0.198. After calibration, mean predicted probabilities were close to the observed prevalences. The crop-fullness calibration intercept was 0.053 and the slope was 0.926, whereas the conditional concentration intercept was -0.203 and the slope was 1.238. The corresponding reliability plots are shown in Figure 4C.

### 3.4 Operating-point performance and conservative rule-in classification

At the prespecified raw-score threshold of 0.50, the crop-fullness model achieved 75.7% sensitivity, 49.0% specificity, and 82.8% precision, with a balanced accuracy of 62.3%. The conditional concentration model achieved 69.5% sensitivity, 54.5% specificity, and 80.4% precision, with a balanced accuracy of 62.0%. These operating points therefore favored detection of positive bees over exclusion of negative bees.

The system provided its most selective output under the conservative rule-in operating point. At the fold-specific thresholds, precision reached 89.8% for crop fullness and 80.4% for conditional concentration, with specificities of 86.9% and 91.7%, respectively. This reduction in false-positive classifications was accompanied by sensitivities of 35.6% and 12.7%. The conservative settings therefore identified smaller subsets of bees classified as positive at higher-specificity thresholds and should be interpreted as rule-in operating points rather than general screening thresholds.

Because the positive classes were common, overall accuracy did not exceed the corresponding majority-class accuracy at the prespecified threshold. Accordingly, precision was interpreted together with prevalence, balanced accuracy, sensitivity, and specificity rather than as a standalone measure of performance. The primary operating points are summarized in Table 2; complete metrics for all evaluated operating points are provided in Supplemental Table S3, and the held-out raw-score distributions are shown in Supplemental Figure S2.

**Table 2.** Prespecified and conservative rule-in operating points. Values are pooled held-out estimates with 95% bootstrap confidence intervals. Conservative thresholds were selected within the corresponding training folds to target approximately 90% specificity.

| **Endpoint** | **Operating point** | **Sensitivity (95% CI)** | **Specificity (95% CI)** | **Precision (95% CI)** | **Balanced accuracy (95% CI)** |
|---|---|---|---|---|---|
| Crop fullness | Raw score 0.50 | 75.7% (71.9-79.4%) | 49.0% (41.1-57.1%) | 82.8% (79.4-86.3%) | 62.3% (57.8-66.6%) |
| Crop fullness | Conservative rule-in | 35.6% (31.5-40.0%) | 86.9% (81.3-92.2%) | 89.8% (85.4-93.9%) | 61.3% (57.8-64.6%) |
| Concentration | Raw score 0.50 | 69.5% (64.5-74.0%) | 54.5% (45.9-62.9%) | 80.4% (76.0-84.7%) | 62.0% (57.2-67.0%) |
| Concentration | Conservative rule-in | 12.7% (9.4-16.1%) | 91.7% (87.0-96.1%) | 80.4% (70.0-90.0%) | 52.2% (49.3-54.9%) |

### 3.5 Spectral channel contributions

Held-out permutation analysis identified structured reliance on a subset of spectral channels. Crop-fullness discrimination depended most strongly on F1, F6, and F5, with mean held-out ROC-AUC decreases of 0.063, 0.044, and 0.035 after permutation. Conditional concentration discrimination depended most strongly on F6 and F2, with mean decreases of 0.120 and 0.057. Importance values near or below zero for several remaining channels indicated limited unique contribution after accounting for correlated predictors. These results describe model reliance and do not establish independent wavelength-specific biological effects. Held-out permutation importance is presented in Supplemental Figure S3.

## 4 Discussion

This study shows that low-cost multispectral sensors can classify crop fullness and crop-liquid concentration in intact honey bee workers. This is the first study to use low-cost multispectral sensing to assess both properties in intact workers. The combination of commercially available sensors and a desktop application makes this approach accessible for honey bee research. A practical advantage is that measurements were obtained under shaded sunlight without a dedicated illumination source. The paired reference sensor accounted for incident illumination, simplifying the optical setup.

The models distinguished crop fullness more clearly than concentration. The crop-fullness model distinguished bees with minimal crop loads from those carrying substantive loads. The crop accommodates different loads by relaxing its muscular enclosure and unfolding its wall as it fills [30]. These structural changes could alter how light passes through the abdomen and may therefore contribute to the spectral differences associated with crop fullness.

The concentration model distinguished lower- from higher-concentration crop liquid, with a ROC AUC of 0.635 compared with 0.698 for crop fullness. Values at or above 15% represented the higher-concentration category, while values below 15% represented the lower-concentration category. Researchers also used a similar division, classifying bees with crop-liquid concentrations below or above 15% sucrose equivalents as water and nectar foragers, respectively [24]. In the present study, these categories describe the concentration of liquid carried by bees with substantive crop loads.

The spectral contributions indicate that visible wavelengths carried useful information about crop fullness and crop-liquid concentration. Crop-fullness classification relied most strongly on bands centered at approximately 415, 590, and 555 nm, whereas concentration classification relied most strongly on approximately 590 and 445 nm. Hyperspectral measurements of cereal weevils have shown wavelength-dependent cuticle reflectance, including low reflectance in the violet–blue region and changes associated with cuticle tanning [31]. Although that study involved a different insect and measurement method, it suggests that cuticle properties could contribute to the informative violet and blue bands in bees. Crop or abdominal geometry, surrounding tissues, pigmentation, and positioning may also influence the recorded spectrum. Because the inputs were SNV-transformed, the important bands describe contributions to the normalized spectral pattern and cannot be assigned directly to specific substances.

Previous spectroscopy studies support the use of abdominal spectra to assess bee physiology. Mated from virgin honey bee queens were distinguished using visible and near-infrared spectra and noted that physiological and morphological changes after mating could contribute to classification [21]. The present findings extend the use of abdominal spectroscopy to crop fullness and crop-liquid concentration in worker bees.

Other spectral sensors could improve the information available for concentration classification. In aqueous sucrose, glucose, and fructose solutions, sugar-related information was identified around 910 nm and concentration- and temperature-dependent changes around 960 and 984 nm [16]. Sensors with separate bands in these regions could complement the present visible measurements by resolving water- and sugar-related spectral features more clearly. Their usefulness in intact bees would depend on the signal reaching the detector through the surrounding tissues.

The approach described here could be developed into a system for real-time monitoring of nectar carriage at the hive entrance. Hive weighing provides information about foraging and resource accumulation, although weight changes integrate bee traffic, food collection and consumption, and moisture changes [10]. Bayir and Albayrak [32] demonstrated remote nectar-flow monitoring based on hive weight for migratory beekeeping. Combining entrance counts with spectral classifications of crop fullness and concentration could provide continuously updated information about returning foragers. Changes in these indicators could help beekeepers recognize the onset, peak, and decline of nectar flow and decide when to transport colonies between forage locations.

Such a system could also provide an indirect index of relative floral-resource abundance within the colony’s foraging range. Continuous colony-weight monitoring and pollen metabarcoding were used to characterize landscape-scale floral-resource availability and its seasonal dynamics [33]. Similarly, real-time monitoring of incoming crop loads and concentration categories, combined with bee traffic, could help compare relative resource availability among periods or apiary locations. Interpreted alongside weather and colony condition, these indicators could connect individual-bee measurements with landscape-level forage assessment and support timely beekeeping decisions.

The approach also has potential applications in behavioral research. Crop volume affects sucrose response thresholds independently of sucrose concentration [8], making crop-fullness information relevant to appetitive behavioral assays. Standardized PER procedures emphasize balancing feeding and starvation to maintain motivation and vitality and discourage abdominal squeezing to empty the crop because it may damage internal organs [9]. Optical assessment could help characterize feeding state before behavioral tests and allow crop fullness to be monitored in the same individuals over time.

The present findings establish the feasibility of spectral classification under the measurement conditions used here. Performance in freely moving bees and in other colonies or environments remains to be established. More informative spectral bands and faster acquisition offer routes toward broader applications, including integration with hive-entrance monitoring.

This study introduces an accessible optical approach for assessing crop fullness and crop-liquid concentration in honey bee workers. It adds information about internally carried resources to the measurements available for studying individual foragers. Its potential extends from characterizing bees for behavioral experiments to real-time monitoring of nectar carriage and relative floral-resource availability. The findings provide a foundation for further development of spectral tools for honey bee research and beekeeping, including management decisions in migratory operations.

## Data availability

All scripts, the ML model, printable 3D models of the parts used in the system, data used to train the ML model, and metrics code are available in the Zenodo database: https://doi.org/10.5281/zenodo.25553910

For further improvements, the GitHub repository also includes all necessary material to replicate the system: https://github.com/baburerdem/BeeCropContent

## Supporting information

Assembly manual

## Acknowledgements

The authors would like to thank Alim Demirtas, Tuna Cakir, Erim Denizaslani, and Furkan Kandemir for their assistance, and the Center for Robotics and Artificial Intelligence (ROMER) at Middle East Technical University (METU) for providing technical resources and logistical support.

## Author contribution

Babur Erdem: Conceptualization; Data curation; Formal analysis; Funding acquisition; Investigation; Methodology; Project administration; Resources; Software; Validation; Visualization; Writing – original draft. Zachary Y. Huang: Supervision; Conceptualization; Writing – original draft.

## Declaration of AI use

During the preparation of this study, the authors used ChatGPT (OpenAI, GPT-6-Sol, September 2026) to assist with the development, refinement, and troubleshooting of Python scripts. The tool was also used to assist with improving the language of the manuscript. However, the authors take all responsibility to the contents here.

