## Supplementary material for "Non-invasive classification of honey bee crop fullness and nectar concentration using low-cost multispectral sensors": Assembly manual

### BEE CROP MEASUREMENT SYSTEM

Assembly guide



**NECESSITIES**

2 AS7341 boards · 2 Arduino Uno boards · 1 breadboard
2 Sensor base prints · 2 Bee casing prints
Microscopy cover slides, masking strips, 8 jumper wires and 2 USB cables

#### 01 PREPARE THE SENSORS

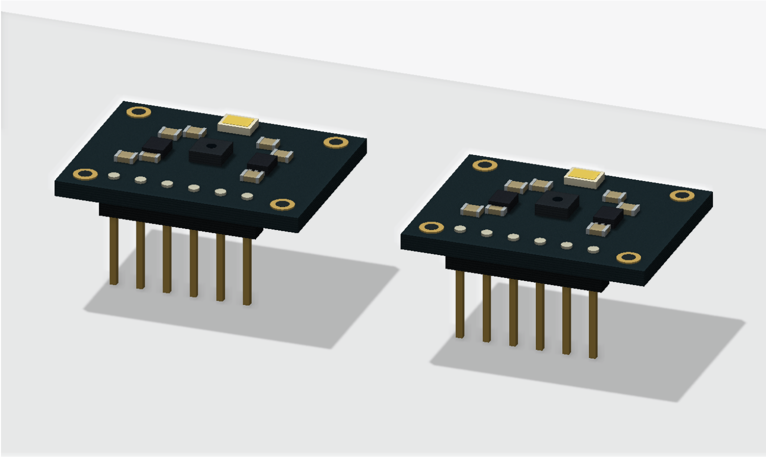

Solder the pin headers. Remove the side cable connectors.

#### 02 POSITION THE BASES

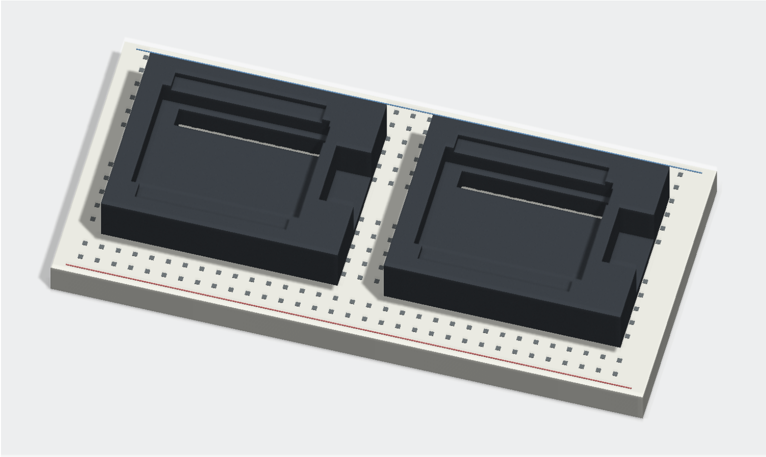

Place both bases on the breadboard. Align the long through-slots with the sockets for the sensor pins.

#### 03 SEAT THE SENSOR BOARDS

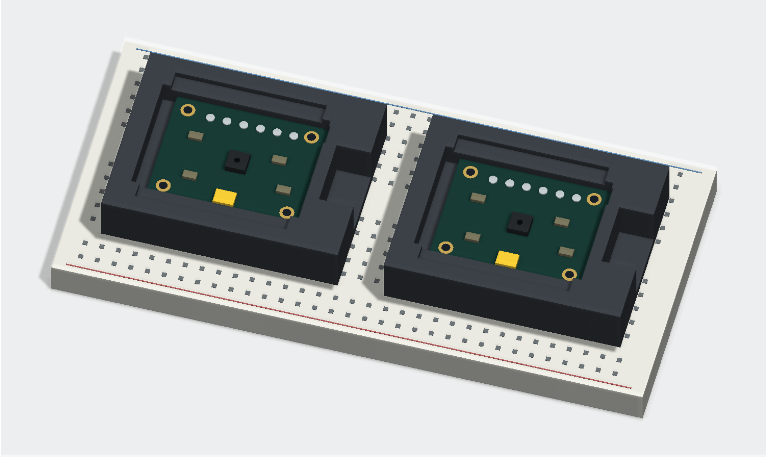

Pass each header row through its base slot and into the breadboard. Keep the sensor boards facing upward.

#### 04 PLACE THE MASKED GLASS

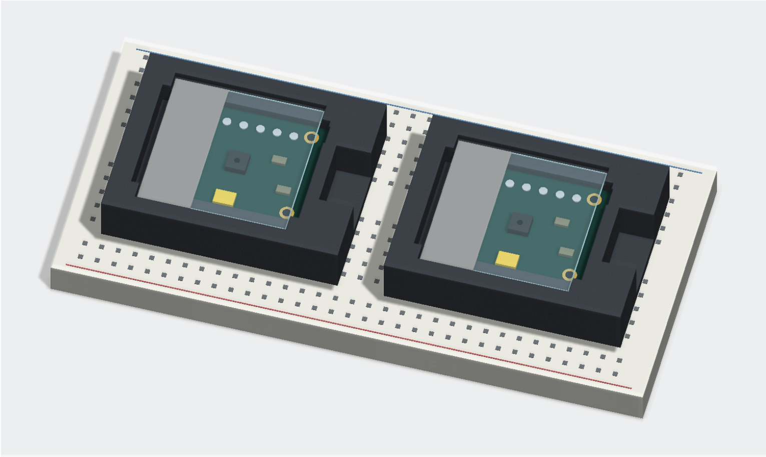

Place a microscopy cover slide over each sensor. Keep the grey mask on one side; the remaining area is clear glass.

#### 05 FIT CASINGS AND UPPER GLASS

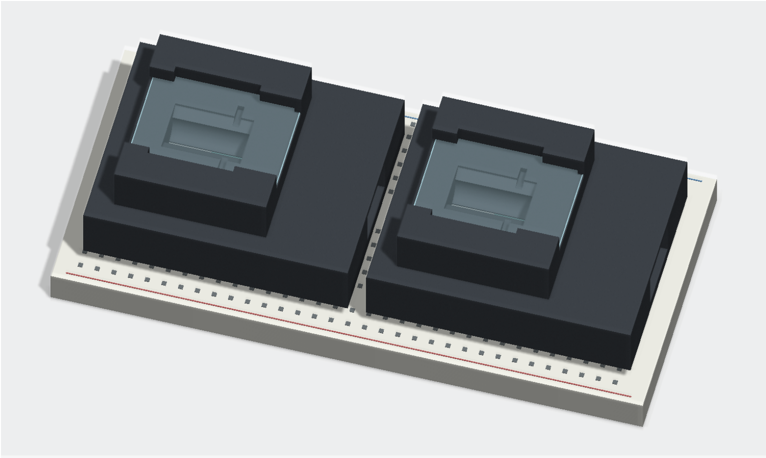

Fit each bee casing over its base. Insert the upper microscopy cover slide into the opposing guide grooves.

#### 06 CONNECT THE TWO CHANNELS

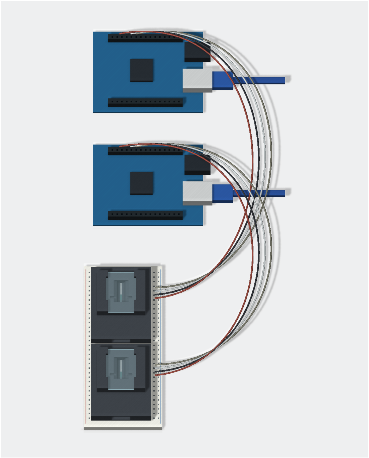

Connect each sensor to its own Arduino Uno using VIN, GND, SDA and SCL. Connect both Uno boards to the computer by USB.

### BEE CROP MEASUREMENT SYSTEM

3D print-outs



#### SENSOR BASE

28.0 × 36.0 × 7.8 mm

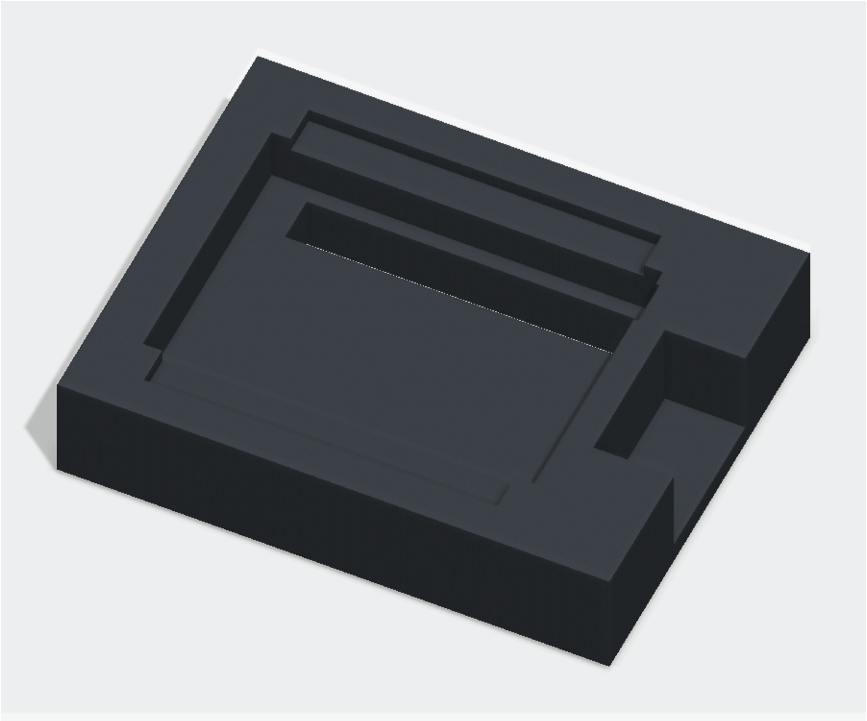

**OBLIQUE VIEW**

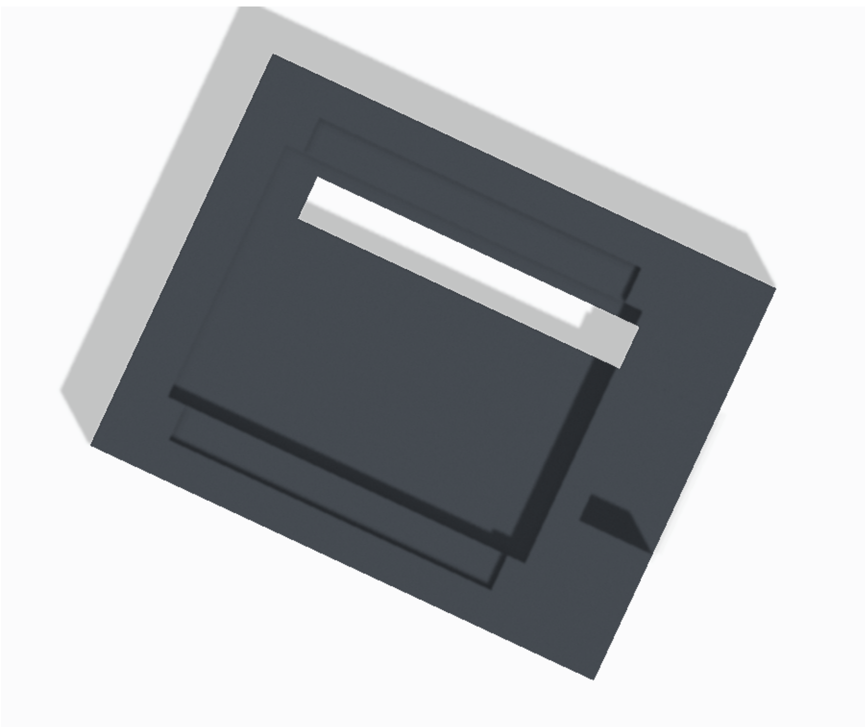

**TOP VIEW**

#### BEE CASING

32.2 × 40.2 × 16.7 mm

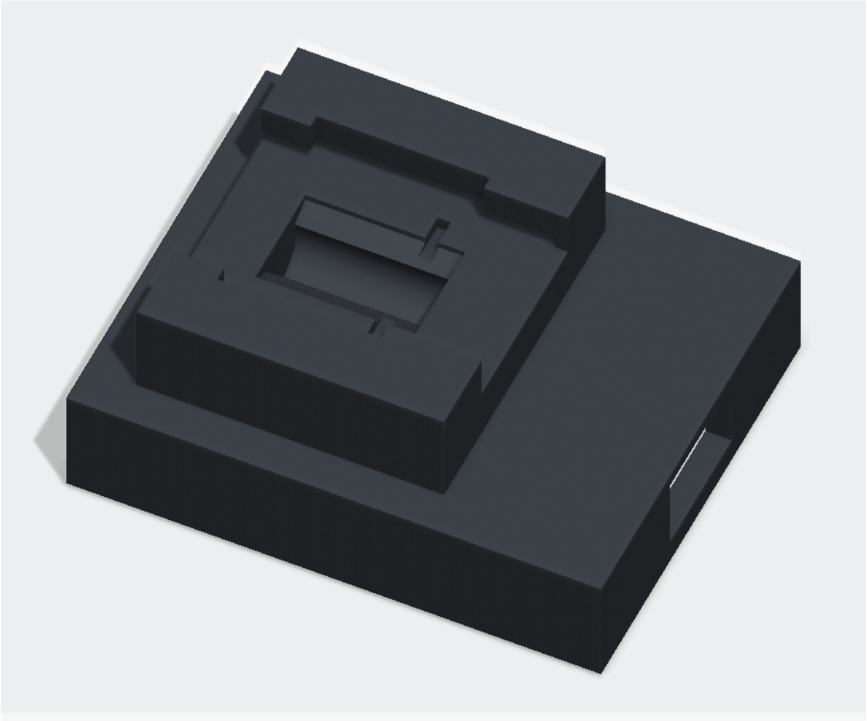

**OBLIQUE VIEW**

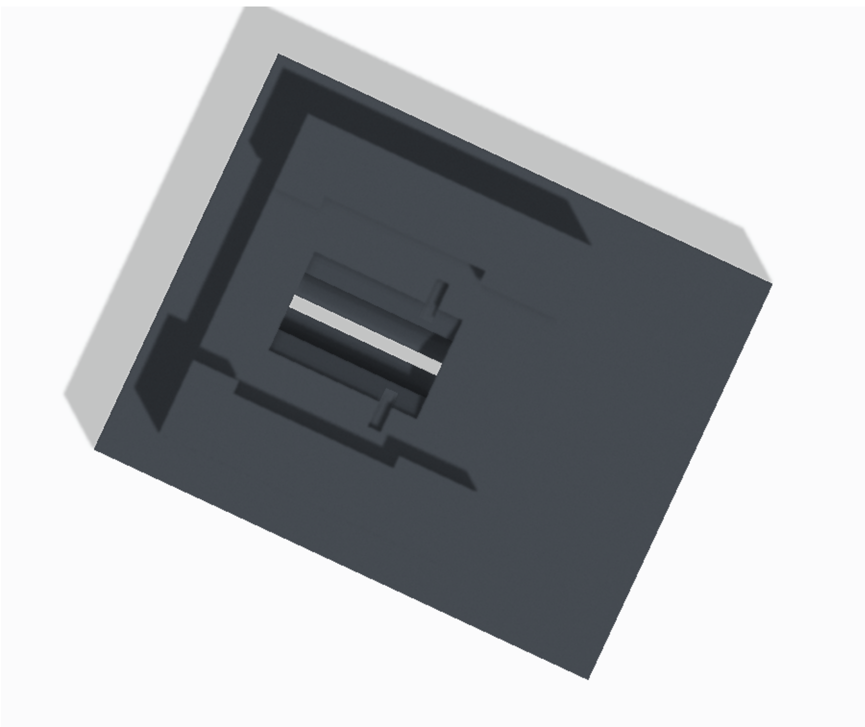

**TOP VIEW**

### BEE CROP MEASUREMENT SYSTEM

Sensor-to-Arduino wirin



Wire one AS7341 sensor to one Arduino Uno as shown below.

Repeat these same four connections for the second sensor and its own Uno.

#### ONE SENSOR to ONE ARDUINO UNO

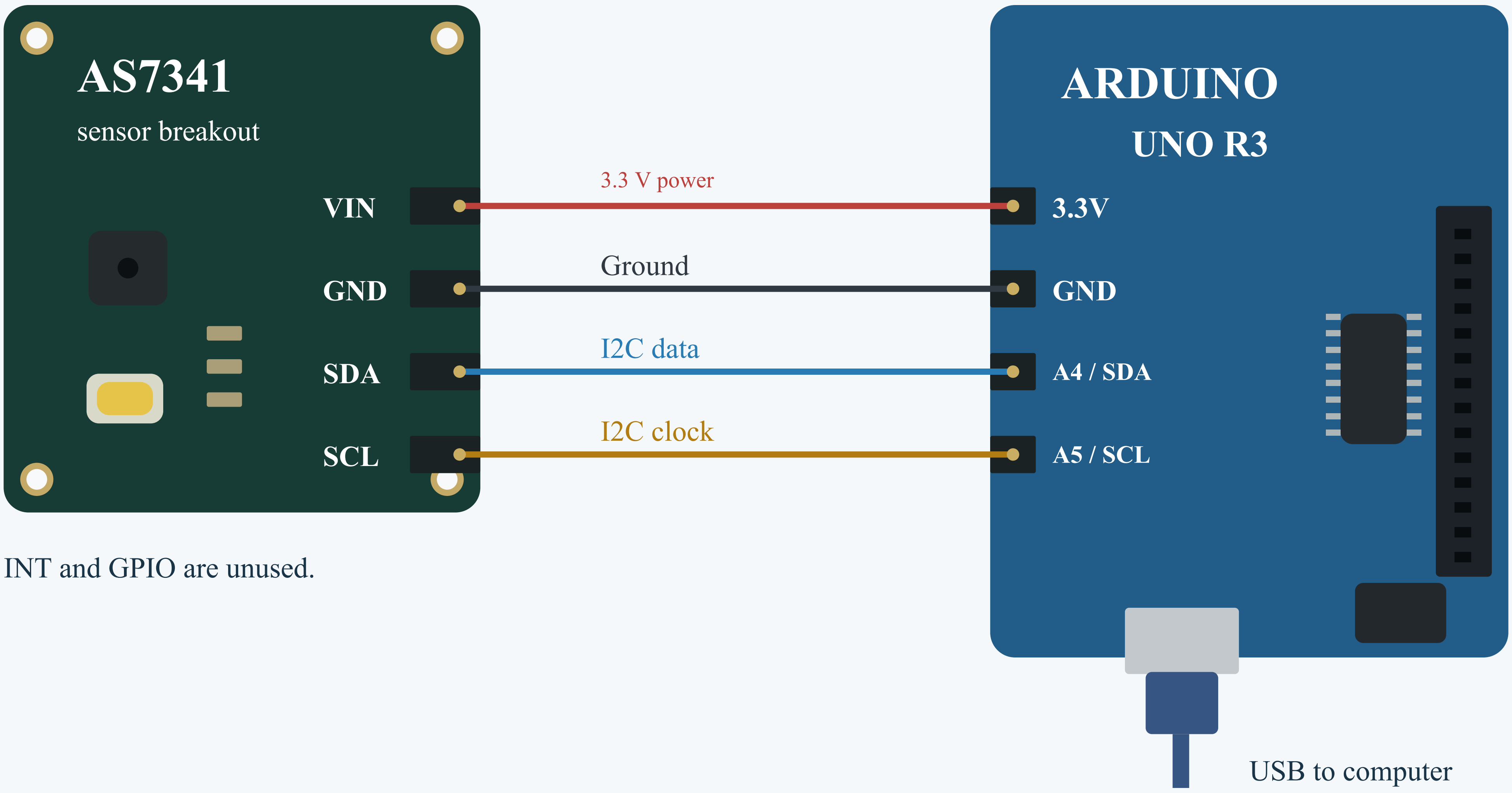



#### PIN CONNECTIONS

| AS7341 sensor | Arduino Uno | Purpose |
| --- | --- | --- |
| VIN | 3.3V | Sensor breakout power |
| GND | GND | Ground |
| SDA | A4 / SDA | I2C data |
| SCL | A5 / SCL | I2C clock |

**VIN on the sensor connects to 3.3V on the Uno.**

Use the soldered sensor headers. Disconnect USB before changing the wiring. The second sensor–Uno pair uses exactly the same connections.
