## Supplemental for "Non-invasive classification of honey bee crop fullness and nectar concentration using low-cost multispectral sensors"

### Supplementary Tables and Figures

#### Classifier specifications

Fixed model specifications used in all nested cross-validation folds and the final deployment fits are summarized in Table S1.

Table S1. Fixed classifier specifications for the crop-fullness and conditional-concentration models.

| Parameter | Crop-fullness model | Conditional-concentration model |
| --- | --- | --- |
| Estimator | HistGradientBoostingClassifier | HistGradientBoostingClassifier |
| Maximum iterations | 300 | 200 |
| Learning rate | 0.01 | 0.10 |
| Maximum tree depth | Unrestricted | 2 |
| Minimum samples per leaf | 20 | 20 |
| L2 regularization | 1.0 | 1.0 |
| Class weighting | Balanced | Balanced |
| Random state | 2026 | 2026 |
| Maximum leaf nodes | 31 | 31 |
| Maximum histogram bins | 255 | 255 |
| Early stopping | Auto | Auto |

#### Fold-level discrimination and threshold variability

Outer-fold ROC AUC values ranged from 0.663 to 0.754 for crop fullness and from 0.601 to 0.658 for conditional concentration. Across-fold threshold standard deviations were 0.059 for crop Youden, 0.015 for crop rule-in, 0.081 for concentration Youden, and 0.036 for concentration rule-in. Threshold variability was greater for conditional concentration, particularly for the Youden operating point.

Table S2. Outer-fold ROC AUC and fold-specific thresholds selected exclusively from the corresponding training data. Conditional-concentration results include only crop-positive bees. Conc., concentration.

| Fold | Crop AUC | Concentration AUC | Crop Youden | Crop rule-in | Concentration Youden | Concentration rule-in |
| --- | --- | --- | --- | --- | --- | --- |
| 1 | 0.723 | 0.636 | 0.634 | 0.806 | 0.519 | 0.918 |
| 2 | 0.663 | 0.648 | 0.626 | 0.797 | 0.547 | 0.895 |
| 3 | 0.683 | 0.658 | 0.620 | 0.831 | 0.503 | 0.939 |
| 4 | 0.754 | 0.601 | 0.590 | 0.796 | 0.601 | 0.930 |
| 5 | 0.686 | 0.655 | 0.491 | 0.818 | 0.703 | 0.849 |

#### Complete operating-point comparison

Table S3. Complete pooled outer-cross-validation operating-point comparison. Acc., accuracy; Bal. acc., balanced accuracy; Sens., sensitivity; Spec., specificity; PPV, positive predictive value; NPV, negative predictive value; F1, F1 score; MCC, Matthews correlation coefficient. Acc., Bal. acc., Sens., Spec., PPV, and NPV are percentages. The calibrated 0.50 threshold is shown diagnostically and was not selected as the primary classification threshold.

| Endpoint | Operating point | Acc. | Bal. acc. | Sens. | Spec. | PPV | NPV | F1 | MCC |
| --- | --- | --- | --- | --- | --- | --- | --- | --- | --- |
| Crop fullness | Raw score 0.50 | 69.4 | 62.3 | 75.7 | 49.0 | 82.8 | 38.3 | 0.791 | 0.228 |
| Crop fullness | Foldwise Youden | 65.7 | 63.8 | 67.4 | 60.1 | 84.6 | 36.2 | 0.750 | 0.239 |
| Crop fullness | Conservative rule-in | 47.7 | 61.3 | 35.6 | 86.9 | 89.8 | 29.4 | 0.510 | 0.208 |
| Crop fullness | Calibrated probability 0.50 | 76.5 | 52.9 | 97.4 | 8.5 | 77.6 | 50.0 | 0.864 | 0.127 |
| Concentration | Raw score 0.50 | 65.4 | 62.0 | 69.5 | 54.5 | 80.4 | 40.0 | 0.745 | 0.221 |
| Concentration | Foldwise Youden | 62.1 | 60.9 | 63.6 | 58.3 | 80.4 | 37.4 | 0.710 | 0.197 |
| Concentration | Conservative rule-in | 34.2 | 52.2 | 12.7 | 91.7 | 80.4 | 28.1 | 0.220 | 0.061 |
| Concentration | Calibrated probability 0.50 | 73.3 | 50.8 | 100.0 | 1.5 | 73.1 | 100.0 | 0.845 | 0.105 |

#### Reference endpoint distributions

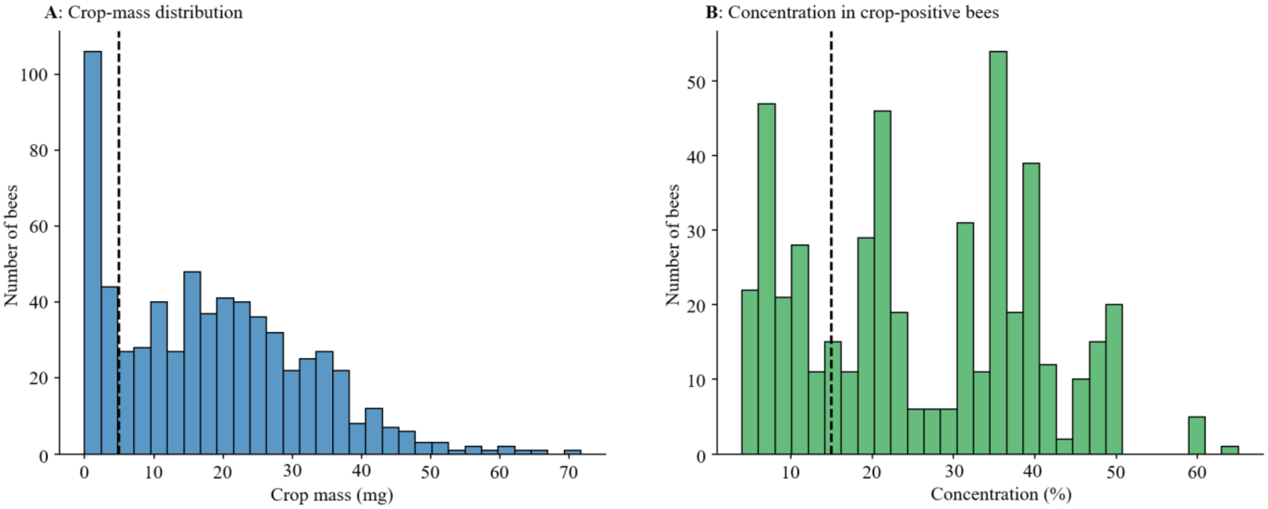


Figure S1. Reference distributions of intact dissected crop mass and crop-liquid concentration (% w/w, sucrose equivalents) among crop-positive bees. Dashed lines mark the prespecified class boundaries of >5 mg and ≥15%.

#### Held-out score distributions

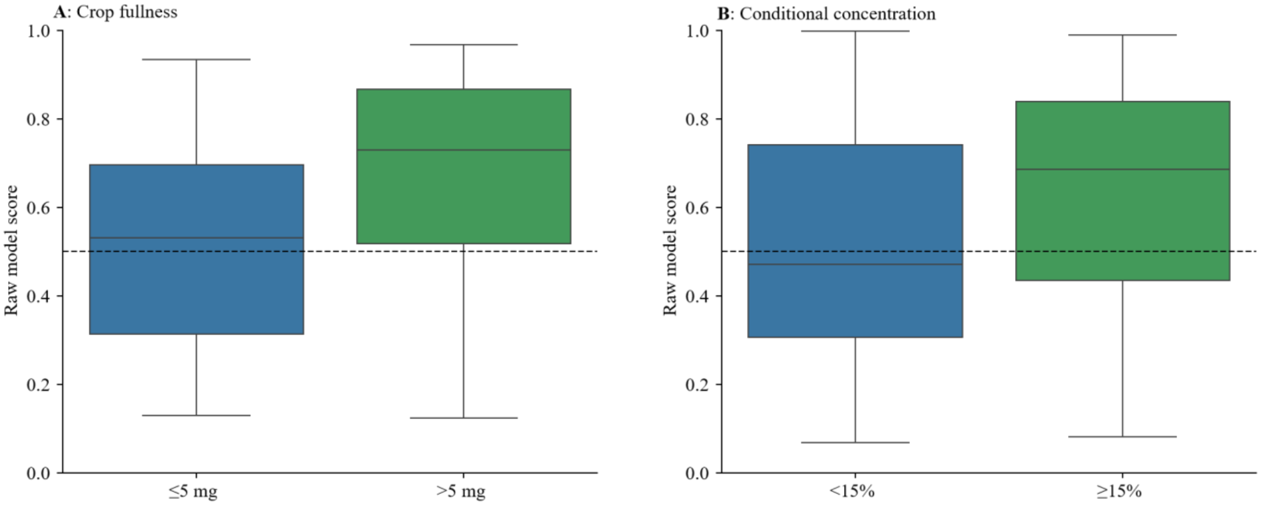


Figure S2. Distribution of pooled outer-fold raw model scores by reference class. Dashed lines show the prespecified raw-score threshold of 0.50. Boxes span the 25th to 75th percentiles (Q1–Q3), with a line at the median. Whiskers extend to the lowest and highest scores within the limits $Q1 - 1.5 \times IQR$ and $Q3 + 1.5 \times IQR$ ($IQR = Q3 - Q1$). The overlap between reference classes is consistent with the modest held-out discrimination of both models.

### Spectral channel contributions

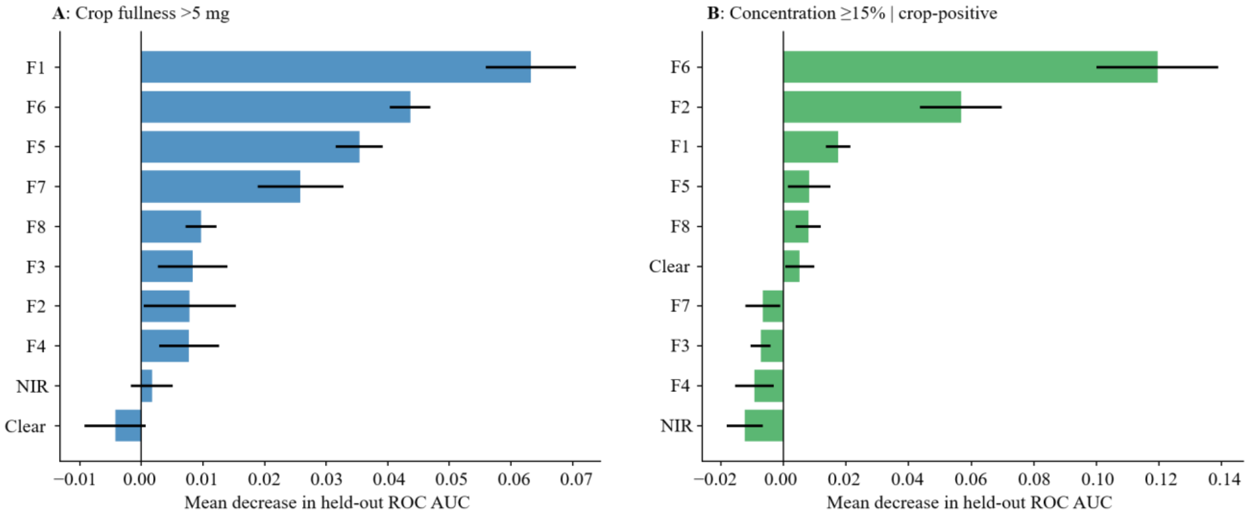



Figure S3. Held-out permutation importance expressed as the mean decrease in outer-fold ROC AUC after permuting each SNV-transformed feature column. Error bars are standard errors across five outer folds. Negative values are compatible with sampling variation, redundancy, or noise.
